# Immune and Aging-Associated Molecular Changes in Analog Astronauts during the AMADEE-24 Mars Analog Mission: An Exploratory Longitudinal Study

**DOI:** 10.64898/2026.12.01.770653

**Authors:** Gisane Lazaryan, Narineh Kianian, Suren Davitavyan, Siras Hakobyan, Andranik Chavushyan, Tamara Sirunyan, Lilit Ghukasyan, Arpi Minasyan, Meline Hakobyan, Hovsep Ghazaryan, Yeva Bareghamyan, Maria Nikoghosyan, Gohar Mkrtchyan, Sofi Atshemyan, Karine Mayilyan, Gevorg Martirosyan, Varduhi Hayrapetyan, Lana Karapetyan, Artur Muradyan, Ani Stepanyan, Gernot Groemer, Roksana Zakharyan, Arsen Arakelyan

**Author notes:** These authors contributed equally to this work (Gisane Lazaryan, Narineh Kianian, Suren Davitavyan, Siras Hakobyan, Andranik Chavushyan). Corresponding author: (AA).

## Abstract

Planetary mission health risks are recognized, but their molecular correlates remain scarcely characterized. This study aimed to investigate immune and molecular-aging changes in analog astronauts during the 15-day uninterrupted phase of the AMADEE-24 Mars analog mission. We profiled analog astronauts (n = 6; four with complete time courses) at baseline and four in-mission time points across the mission, using bulk RNA sequencing of peripheral blood mononuclear cells (PBMCs), telomere length measurement, and plasma cytokine profiling. Aging-, senescence-, and telomere-maintenance-associated gene signatures in PBMCs changed significantly during the mission, whereas decreases in genomic telomere length and increases in transcriptomic age were nominal only and did not survive multiple-testing correction. Inferred cell fractions shifted only early, while inferred cell-type-specific transcriptional programs were initially dominated by acute inflammatory signatures that attenuated but did not return to baseline. Downregulated gene counts were highest at the later mission time points and were disproportionately enriched for non-coding transcripts. Plasma CD163 declined by mission end, consistent with attenuation of inflammation. These exploratory findings point to short-term, stress-associated changes in aging and immune programs, warranting larger, controlled studies to disentangle ground-phase stressors.

## Introduction

Deep space and planetary missions pose a range of health risks, including prolonged exposure to cosmic ionizing radiation, microgravity, psychological effects of prolonged isolation and confinement, limited access to medical facilities, dietary impacts, physical endurance during extravehicular activities (EVA), and failure of life-support systems [1,2]. While microgravity and ionizing radiation effects can be studied in low orbit [3–6] or using model organisms [7–10], the effects of living on the Martian surface can, at present, be studied only in simulated settings during analog missions [11]. Importantly, terrestrial analog missions reproduce selected operational conditions relevant to planetary exploration, including confinement, structured workloads, communication procedures, altered routines, and simulated extravehicular activities, but do not reproduce microgravity, space radiation, or Martian gravity and atmospheric conditions. Therefore, they complement, rather than replace, spaceflight and exposure-specific models.

Despite the growing number of Mars analog missions, relatively few have explored molecular and transcriptomic responses in human participants. Most studies have focused on operational, psychological, or physiological parameters [12–15], while the underlying molecular adaptations during such missions remain largely unexplored [12,16]. Understanding these molecular responses is crucial for identifying potential risks related to immune dysregulation, oxidative stress, inflammation, and accelerated biological aging that may threaten astronaut health during long-duration spaceflight [17].

The AMADEE Mars analog missions, led by the Austrian Space Forum (OeWF), focus on human-robotic interaction and on testing technologies and hardware under simulated Mars conditions [18]. In 2024, the AMADEE-24 mission, held in Armenia, aimed to study equipment behavior, test life-detection and geoscience platforms, and assess robotic support in a region with geological and topographic features similar to Mars [19].

Within the AMADEE-24 mission, we collected blood from analog astronauts (AAs) at a pre-mission baseline and four in-mission time points. Combining peripheral blood mononuclear cell (PBMC) bulk RNA sequencing, digital cytometry, gene-set scoring, plasma protein profiling, and relative telomere length measurement, we explored longitudinal changes in immune cell composition, cell type-assigned transcriptional programs, aging- and senescence-associated gene signatures, and circulating inflammation-related proteins. The aim of this exploratory study was to generate hypotheses on immune and molecular-aging changes associated with the combined ground-phase stressors of an analog mission.

## Materials and Methods

### Ethics statement

The study was conducted in accordance with the Declaration of Helsinki. All participants provided written informed consent. The study was approved by the Ethics Committee of the Institute of Molecular Biology NAS RA (IRB/IEC: IRB00004079, Approval #9/2023).

### Study participants

The AMADEE-24 crew consisted of six healthy analog astronauts (two females and four males, 37-44 years). The initial isolation period began on March 15, 2024, but was interrupted on March 19 because of technical issues and adverse weather conditions. Isolation resumed on March 22 and continued uninterrupted through April 5, corresponding to the 15-day study period analyzed here [20]. The pre-isolation baseline sample was collected on March 8 (BM), upon the crew’s arrival in Armenia. Subsequent blood samples were collected during the resumed isolation phase on days: March 25 (M03), March 30 (M08), April 2 (M11), and April 5 (M15) (S1 Table). Data on the participants’ physiological conditions during the mission (e.g., sleep quality, fatigue) were not collected. To the best of our knowledge, none of the analog astronauts took any medication during the study period.

Not all samples were available at each time point. AA6 exited the study early for non-mission-related reasons (only baseline sample was collected), and blood collection from AA3 was unsuccessful at M03 and M15 (S2 Table).

### Blood collection and sample processing

Morning fasting venous blood (3 mL) was collected by venipuncture into K2-EDTA tubes (Greiner Bio-One, Cat# 454246) and stored at 4°C for a maximum of 3 hours before processing. PBMCs were isolated from 1-2 mL whole blood by density-gradient centrifugation over Histopaque®-1077 (Sigma-Aldrich, Cat#10771). Depending on the density of the blood sample, whole blood was used directly or diluted with PBS at an approximate 1:1 ratio, and then layered over Histopaque-1077 at a 1:1 ratio. Gradients were centrifuged at 1500 × g for 35 min at 4°C. The PBMC layer was recovered from the interface and washed twice in PBS (1500 × g, 15 min). Cells were counted and viability assessed with a LUNA-II™ Automated Cell Counter (Logos Biosystems) using LUNA™ Cell Counting Slides (Cat#L12001), and approximately 1 million PBMCs were resuspended and preserved in 1x DNA/RNA Shield (Zymo Research, Cat#R1200-25) in aliquots and stored at −80°C until nucleic acid extraction.

Plasma was collected from 1 mL of whole blood by centrifugation at 1500 × g for 10 min, then aliquoted and stored at −80°C until analysis.

### Nucleic acid extraction

Total RNA was isolated from PBMCs using the Quick-RNA Miniprep Kit (Zymo Research, Cat#R1054), including DNase I treatment. Genomic DNA was extracted from a separate PBMC aliquot using the Maxwell® RSC Genomic DNA Kit (Promega, Cat#AS1880) on the Maxwell RSC Instrument (Promega). Cell-free DNA was isolated from 500 µL plasma using the QIAamp DNA Blood Mini Kit (QIAGEN, Cat#51104). All extractions were performed according to the manufacturers’ instructions.

DNA purity (A260/A280 and A260/A230) was measured on a NanoPhotometer N120 Touch (IMPLEN), and DNA concentration was quantified using the Qubit™ 1X dsDNA Broad Range Assay Kit (Invitrogen, Thermo Fisher Scientific, Cat#Q33266) on a Qubit Flex Fluorometer (Thermo Fisher Scientific). RNA integrity (RIN) was determined on an Agilent TapeStation 4150 using the High Sensitivity RNA ScreenTape, ladder, and sample buffer (Agilent Technologies, Cat#5067-5579, Cat#5067-5581, and Cat#5067-5580, respectively), and RNA concentration was quantified using the Qubit™ RNA High Sensitivity Assay Kit (Cat#Q32852) on the Qubit Flex Fluorometer. RNA integrity numbers ranged from 4 to 9.5; no samples were excluded on the basis of RIN.

### RNA sequencing library preparation and sequencing

Poly(A)-selected, strand-specific RNA-seq libraries were prepared from 200-300 ng of total RNA per sample using the Illumina Stranded mRNA Prep, Ligation, with the RNA UD Indexes Set B (Ligation) (Illumina, Cat#20091657), following the manufacturer’s protocol. Library size distribution was assessed on an Agilent TapeStation 4150 using D1000 ScreenTape and reagents (Agilent Technologies, Cat#5067-5582 and Cat#5067-5583), and library concentration was quantified using the Qubit™ 1X dsDNA Broad Range Assay Kit on a Qubit Flex Fluorometer. Libraries were normalized, pooled in equimolar amounts, and sequenced in a single batch on the Illumina NextSeq 2000 platform using NextSeq 2000 P3 Reagents (200 cycles; Cat#20040560), generating an average of 42 million 2 × 100 bp paired-end reads per sample. All libraries achieved Q30 > 94.5%. Base calls were demultiplexed and converted to FASTQ using BCL Convert v4.2.7. Detailed sequencing metrics are provided in S3 Table.

### Telomere length quantification

Relative telomere length (RTL) in genomic DNA and cell-free DNA (cfDNA) was measured by singleplex quantitative PCR (qPCR), amplifying the telomere (T) and the single-copy gene HBB (S, β-globin) in separate reactions [21], on a Bio-Rad CFX-96 system (Bio-Rad Laboratories). Telomere primers telg (5′-ACACTAAGGTTTGGGTTTGGGTTTGGGTTTGGGTTAGTGT-3′) and telc (5′-TGTTAGGTATCCCTATCCCTATCCCTATCCCTATCCCTAACA-3′), and HBB primers HGBF (5′-GTGCACCTGACTCCTGAGGAGA-3′) and HGBR (5′-CCTTGATACCAACCTGCCCAG-3′) [21] were used at 200 nM in 20 µL reactions containing 20 ng of input DNA and 5x HOT FIREPol® EvaGreen® qPCR Supermix (Solis BioDyne, Cat#08-36-00001). Cycling conditions were 95°C-12 min, (95°C-15s, 60°C-20s, 72°C-20s) × 40 for both the telomere and HBB amplicons. All samples were run on a single plate. Relative T/S ratios were calculated by the ΔΔCt method [21] and normalized to the geometric mean of the baseline (BM) samples. For cfDNA, 4 µL of eluate was used per reaction.

### Multiplex protein quantification

Plasma concentrations of MMP-9 (*MMP9*), CXCL-9 (*CXCL9*), CCL-18 (*CCL18*), CD163, MMP-2 (*MMP2*), Galectin-3 (*LGALS3*), MIP-3α (*CCL20*), VEGF (*VEGFA*), M-CSF (*CSF1*), PDGF-BB (*PDGFB*), G-CSF (*CSF3*), CCL22 (MDC), and YKL-40 (*CHI3L1*) were quantified using the LEGENDplex™ Human Tumor-Associated Macrophage Panel (13-plex; BioLegend, Cat#741448). 25 µL of plasma was incubated with analyte-specific capture beads, followed by biotinylated detection antibodies and streptavidin-phycoerythrin, according to the manufacturer’s protocol. Fluorescence was acquired using an LSR II flow cytometer (BD Biosciences), and analyte concentrations were calculated from assay-specific standard curves using LEGENDplex™ Data Analysis Software [22].

### Sequencing data preprocessing and alignment

Raw sequencing reads were quality-controlled using FastQC (v0.11.9) [23] and adapter-trimmed with Trim Galore (v0.6.10) [24] with default parameters. Trimmed reads were aligned to the human reference genome (GRCh38.p14; GenBank: GCA_000001405.29) using STAR (v2.7.10a) [25] with quantMode enabled to generate raw read counts with GCF_000001405.40_GRCh38.p14_genomic.gtf gene annotation.

### Cell type deconvolution and functional profiling

Immune cell proportions were estimated with CIBERSORTx [26,27] using the LM22 signature matrix, run on the CIBERSORTx web portal (https://cibersortx.stanford.edu). Input expression was provided as CPM. Deconvolution was performed in relative mode with 500 permutations and B-mode batch correction. The 22 LM22 subtypes were aggregated to 10 cell types for reporting by summing related subtypes.

Cell-type-specific expression profiles were imputed with the CIBERSORTx high-resolution module by imputing transcriptomic profiles for each cell type and selecting the top 1000 expressed genes. Functional program activity was quantified with GSVA (v2.0.7) [28] applied to the imputed per-cell-type expression matrices, using the gsva method with a Gaussian kernel against a combined collection of MSigDB Hallmark, GO, REACTOME, and KEGG MEDICUS gene sets together with the Blood Transcription Modules (BTM) [29] (a total of 1,458 gene sets).

Per-time-point changes in cell fractions and program scores relative to baseline were tested as described under Statistical analysis.

### Transcriptomic age estimation

Transcriptomic age of PBMCs was estimated with two clock algorithms: RNAAgeCalc (v1.18.0) [30] and the Bayesian framework for age prediction (BAGE) [31]. For RNAAgeCalc, the tissue = “blood” setting was used with the signature = “all”, and chronological age was supplied. BAGE was applied following the developers’ recommended workflow [31]. Both tools accept raw gene counts as input and apply their own internal normalization. For each sample, both the predicted transcriptomic age and its deviation from that participant’s own baseline (BM) prediction were computed.

### Sex inference from transcriptomic data

As a sample-identity quality-control step, transcriptomic sex was inferred from the log2CPM expression matrix using the Immune Sex Expression Signature (iSEXS) [32]. Samples were separated by sex along the first principal component of the iSEXS genes. Assignments were confirmed by *XIST* expression (high in inferred females, low or absent in inferred males) and were concordant with recorded participant sex (Fig A in S1 Appendix). Sex was used only for this concordance check and was not included as a variable in downstream analyses.

### Transcriptome pattern analysis

Individual transcriptomic portraits were generated with oposSOM (v3.0.6) [33,34] from log2 CPM expression derived with edgeR (v4.4.2) [35]. The SOM algorithm uses an unsupervised neural network algorithm to project high-dimensional expression data onto a discretized two-dimensional grid of nodes while preserving the topological properties of the data. In this way, genes with correlated expression profiles across samples map to the same or adjacent nodes and aggregate into clusters of co-expressed genes. The resulting transcriptional landscapes are visualized using a color gradient, where blue and red indicate under- and over-expression relative to the log-mean expression of each gene, respectively. In this “SOM portrait” view, co-regulated gene modules appear as distinct overexpressed modules or “spots” [34]. This portrayal allows differentially co-expressed spots to be compared across time points and participants.

Here, 10,963 genes from all samples were mapped onto a 45 × 45 grid, yielding 2,025 metagenes. Co-regulated metagenes were aggregated into overexpression spots using oposSOM’s spot-detection settings, and spots detected across the sample set were summarized in a global overexpression summary map (spots A-Q). Functional annotation of spots was performed with Fisher’s exact test against the gene set collection provided in the oposSOM package [33,34].

Individual transcriptional trajectories were visualized by multidimensional scaling (MDS) of per-sample spot expression profiles with Euclidean distance, using the plotMDS function from limma [36]. The major spot signatures were projected onto the MDS space as vectors to indicate their directional contribution.

Gene-set Z-scores (GSZ) for aging-, senescence-, and telomere-maintenance-associated gene sets were computed within oposSOM [33] from the expression data. These gene sets were obtained from a gene set collection available in the oposSOM package [33,34].

### Statistical analysis

Unless otherwise stated, adjusted p < 0.05 was considered statistically significant. No imputation of missing samples was performed; each model used only the observations available at the relevant time point. All statistical analyses were performed in R (v4.4) [37]. Figures were generated using ggplot2 (v3.5.1) [38] together with patchwork (v1.3.0), ggalluvial (v0.12.5), ggplotify (v0.1.2), gridExtra (v2.3), pheatmap (v1.0.12), and RColorBrewer (v1.1-3). Data handling used the tidyverse (v2.0.0) collection of packages [39]. Code and intermediate files are available at Zenodo (https://zenodo.org/records/21859878).

Because each analog astronaut (AA) contributed repeated samples across mission time points, every analysis used a repeated-measures structure in which AA identity was modeled as a random or blocking factor, and each mission time point (M03, M08, M11, M15) was contrasted against the pre-mission baseline (BM) as the reference level. The incomplete time courses (AA6, baseline sample only; AA3, no M03 or M15 sample) were accommodated by the repeated-measures models. The number of samples contributing to each assay at each time point is given in S2 Table, and per-participant availability and metadata are in S1 Table.

Differential gene expression was analyzed with DESeq2 (v1.46.0) [40] using a paired within-subject design (design formula ∼ AA + RIN + Timepoint), where AA is a fixed blocking factor absorbing time-invariant between-participant differences, RIN adjusts for RNA integrity, and Timepoint provides the baseline-referenced contrasts. Low-abundance genes were filtered prior to modeling, and effect sizes were shrunk with apeglm (v1.28.0) [41].

To avoid over-parameterization and collinearity in this small cohort, expression-derived and inferred variables were not entered as separate covariates. Genes with |log2FC| > 1 and FDR-adjusted p < 0.05 were considered differentially expressed. As an orthogonal check, the same contrasts were fit with limma (v3.62.2) [36] using duplicateCorrelation to estimate within-AA correlation. As a further sensitivity analysis for cell composition, the inferred fractions were centered-log-ratio transformed, summarized by their first principal component, and added to the primary model as a single covariate. The analysis was also repeated in the four participants (AA1, AA2, AA4, AA5) with complete trajectories.

Inferred cell-type fractions (CIBERSORTx, LM22) [26], cell-type-assigned transcriptional program scores (GSVA on CIBERSORTx high-resolution expression) [28], and plasma protein concentrations (13 analytes) were analyzed with limma (v3.62.2) [36], and estimating within-AA correlation via duplicateCorrelation and testing each time point against baseline. Cell fractions were standardized across samples before modeling (S6 Table); program scores with |log2FC| ≥ 0.5 and Benjamini-Hochberg-adjusted p < 0.05 were considered significant (S7 Table).

Relative telomere length (genomic and cell-free) and transcriptomic age (RNAAgeCalc and BAGE), and Gene-set Z-scores (GSZ) for aging-, senescence-, and telomere-maintenance-associated sets were analyzed with linear mixed-effects models (lmerTest, v3.1-3) [42]. Baseline-referenced contrasts were estimated with emmeans (v1.11.1) [43] and adjusted using the Dunnett method; both nominal and Dunnett-adjusted p-values are reported (S5 Table). Gene-set Z-scores (GSZ) values were corrected with Benjamini-Hochberg correction both globally and within each time point (S4 Table).

P-values are reported to one significant figure for p ≥ 0.001 and in scientific notation below that. The effect estimates and standard errors are given to two decimal places. Full-precision values are provided in the Supplementary Tables.

### Functional annotation of differentially expressed genes

Over-representation analysis (ORA) of differentially expressed genes against Gene Ontology (GO) terms (BP, MF, and CC; minGSSize: 10, maxGSSize = 500) was performed with clusterProfiler (v4.14.6) [44], using org.Hs.eg.db (v3.20.0) [45] for identifier mapping. The universe consisted of all genes entered into differential expression analysis. Terms were considered enriched at a Benjamini-Hochberg-adjusted p < 0.05. Up- and downregulated DEGs were analyzed separately at each contrast. enrichplot (v1.26.6) [46] was used to visualize ORA results.

Functional terms associated with differentially expressed lncRNAs were assessed with lncRNAlyzr [47] for up- and downregulated lncRNA sets separately. lncRNAlyzr infers function from ARCHS4 co-expression, and the returned terms describe the biological programs of protein-coding genes co-expressed with the input lncRNAs.

### Gene annotation and biotype classification

To classify transcripts by coding potential, gene symbols returned by STAR were mapped to Ensembl gene_biotype records using biomaRt (v2.62.1) [48] against Ensembl release 116. Genes with a protein_coding biotype were classified as coding, and genes with a recognized non-coding biotype (for example, lncRNA, snoRNA, snRNA, or miRNA) as non-coding. Symbols that could not be resolved to an Ensembl biotype record were retained as unannotated. The difference in coding versus non-coding composition between up- and downregulated DEGs was tested with Fisher’s exact test on confidently annotated transcripts.

## Results

### Aging-related transcriptomic signals, telomere length, and RNA clocks in PBMCs of analog astronauts

We first assessed whether aging-related signals are present in the transcriptome. We used gene set Z-score (GSZ) values to evaluate expression changes in predefined gene sets associated with aging, telomere maintenance, and senescence, drawn from a comprehensive gene set collection in the oposSOM package [33]. From 77 gene sets 44 showed at least one significant effect (adjusted for multiple tests) at any time point. We observed bell-shaped GSZ scores in aging and senescence-associated gene sets, while telomere maintenance gene sets mostly showed a U-shaped profile (Fig 1; S4 Table).

**Fig 1.**
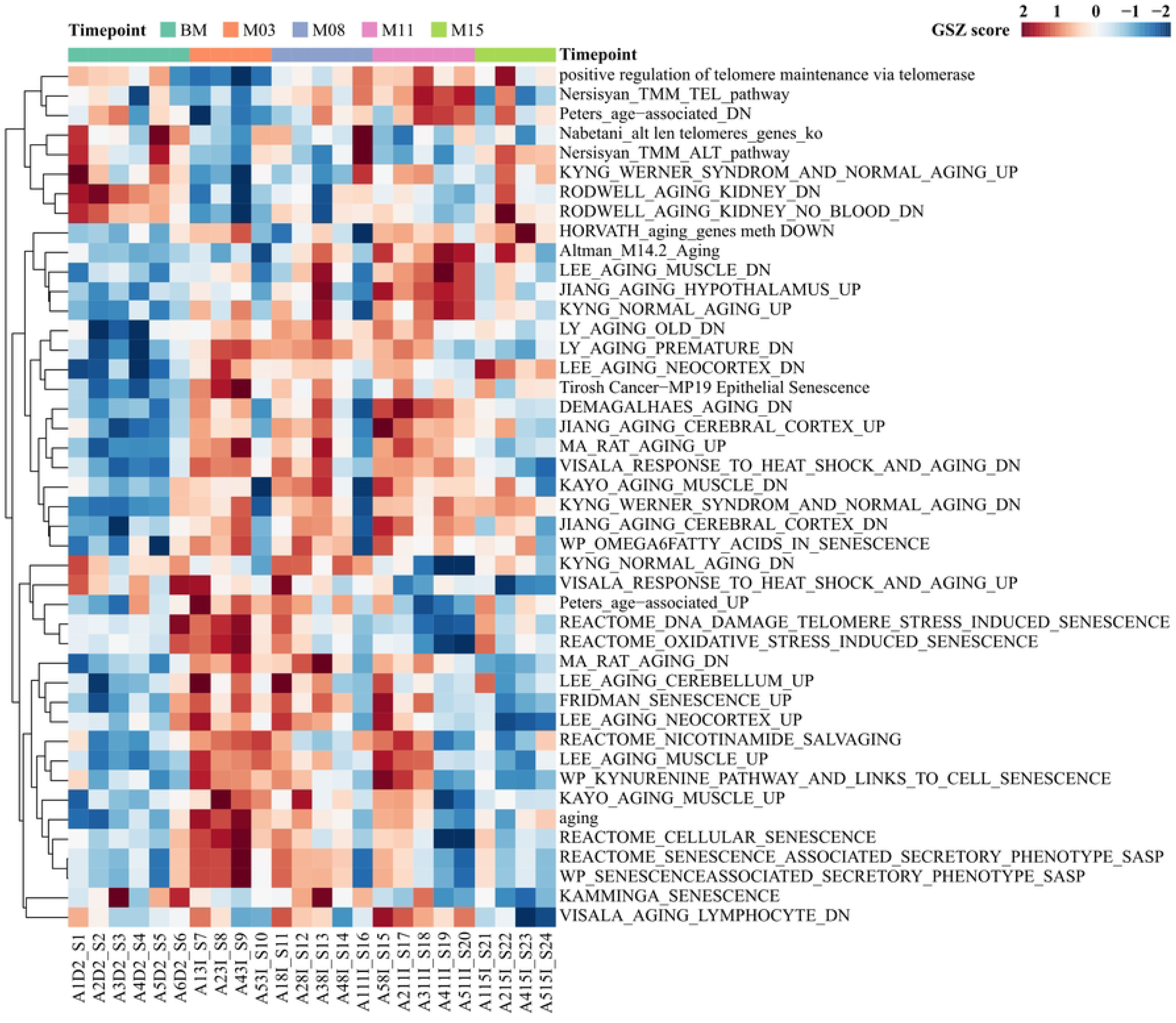
Activity of gene sets associated with aging, telomere maintenance, and senescence across the AMADEE-24 mission. Heatmap of gene set Z-scores (GSZ) computed from bulk PBMC RNA-seq for 44 gene sets (rows) with at least one significant time-point effect relative to baseline (BM) after FDR adjustment. Columns are individual samples (n = 24), annotated by time point (top bar). Color encodes row-scaled GSZ.

Despite this gene-set-level signal, changes in gRTL, cfRTL, and two RNA age clocks did not show a clear pattern across individual AAs (Fig B in S1 Appendix), suggesting individual trajectories rather than a common signal throughout the mission. However, we attempted to investigate whether group-level signals of these aging-associated parameters could nonetheless be detected at individual mission time points relative to baseline with linear mixed-effects models (see Materials and Methods, S4 and S5 Tables).

Groupwise decrease in genomic telomere length (as T/S ratio) was observed on M08 of isolation compared to pre-mission levels (N = 5, Effect = −0.55, S.E. = 0.25, df = 15.73, nominal p = 0.05) (Fig C in S1 Appendix, panel A). In contrast, cfRTL levels did not change significantly throughout the time points (Fig C in S1 Appendix, panel B).

We also performed RNA clock estimation (in years) in PBMC RNA sequencing data using two models: RNAAgeCalc trained with the “blood” model and the recently published BAGE model specifically trained for PBMCs (see Materials and Methods). No significant deviation from baseline predicted RNA age was observed for RNAAgeCalc (Fig C in S1 Appendix, panels C and E), while BAGE clock increase was significant on M08 (N = 5, Effect = 6.05, S.E. = 2.73, df = 15.93, nominal p = 0.04) and M11 (N = 5, Effect = 7.23, S.E. = 2.74, df = 15.93, nominal p = 0.02) time points (Fig C in S1 Appendix, panels D and F). It is worth noting that the observed significant changes at nominal p-values were transient and were not sustained at M15. Furthermore, all mentioned nominal p-values did not withstand the Dunnett multiple correction.

Thus, our results identified modest and transient changes in molecular aging and senescence-associated signals in the PBMCs of the AAs during the mission.

### Inference of immune cell composition and transcriptional programs in analog astronauts

To characterize longitudinal changes in inferred PBMC composition, we estimated immune cell-type fractions (as percentages, transformed to z-scores) from the bulk PBMC RNA-seq samples using CIBERSORTx digital cytometry with the LM22 signature matrix (Fig 2; see Materials and Methods). At M03 relative to baseline, we observed a higher inferred neutrophil fraction (Effect = 2.04, nominal p = 5.0 × 10⁻⁵, FDR adjusted p = 4.6 × 10⁻⁴), a higher mast cell fraction (Effect = 1.60, nominal p = 0.001, FDR adjusted p = 0.007), and a lower B cell fraction (Effect = −1.44, nominal p = 0.004, FDR adjusted p = 0.01). At later time points (M08 to M15), these differences were not statistically significant, although point estimates showed distinct time courses over the mission (Fig D in S1 Appendix; S6 Table).

**Fig 2.**
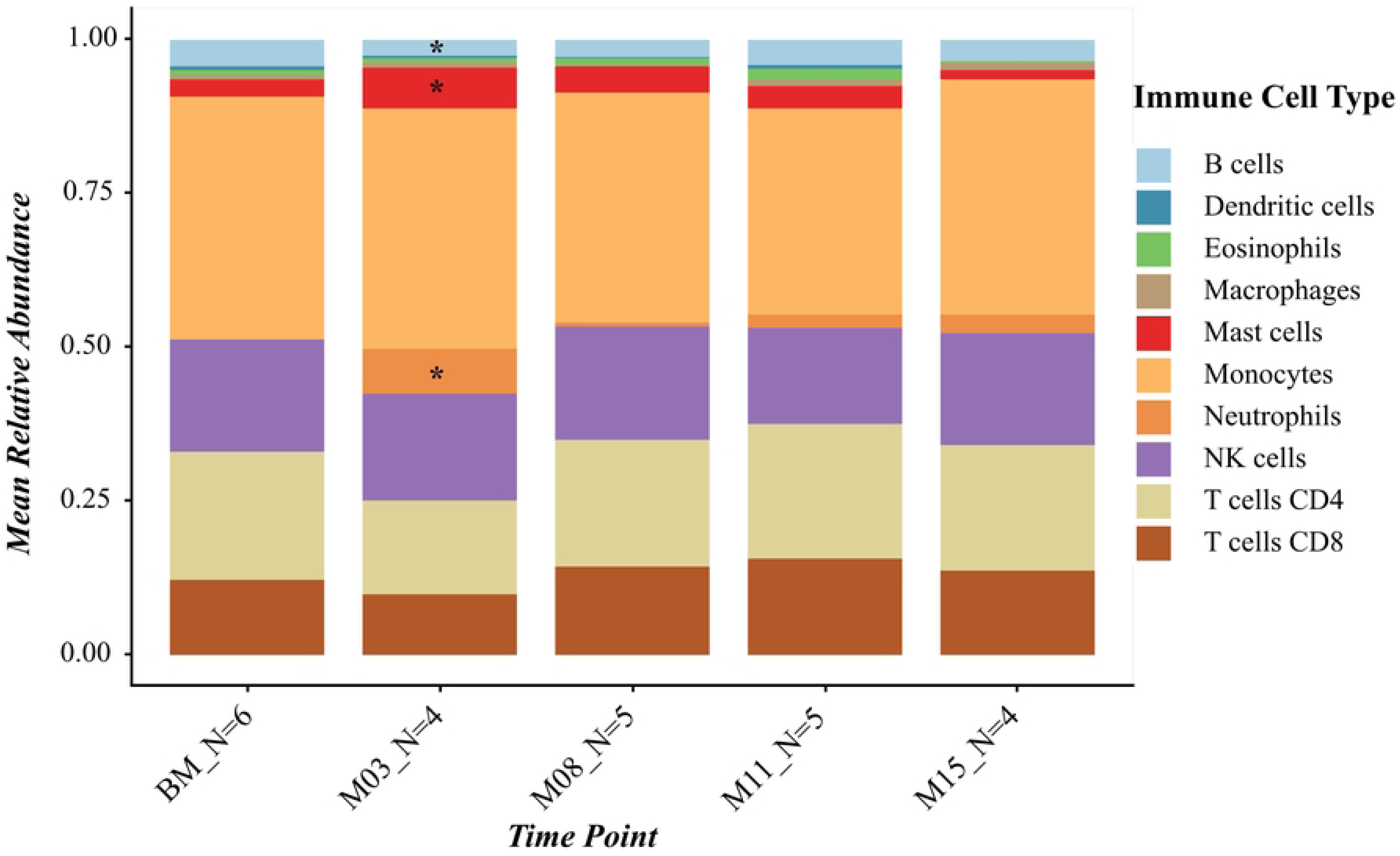
Changes in deconvolution-inferred blood cell-type fractions in analog astronauts (AAs) across the AMADEE-24 mission. Mean relative abundances of inferred PBMC cell types at BM, M03, M08, M11, and M15 are shown as stacked bars. Labels below each bar indicate the time point and number of samples (N). Fractions were estimated from bulk RNA-seq data using CIBERSORTx. *p < 0.05 (FDR-adjusted).

We then inferred cell type-assigned transcriptomic programs from the same samples using CIBERSORTx in high-resolution mode with GSVA scoring (see Materials and Methods). Significantly altered programs were detected in six inferred cell types: neutrophils, mast cells, monocytes, NK cells, CD4 T cells, and CD8 T cells (Fig 3; S7 Table). NK cell-assigned programs were altered at only two contrasts in total and are not discussed further.

**Fig 3.**
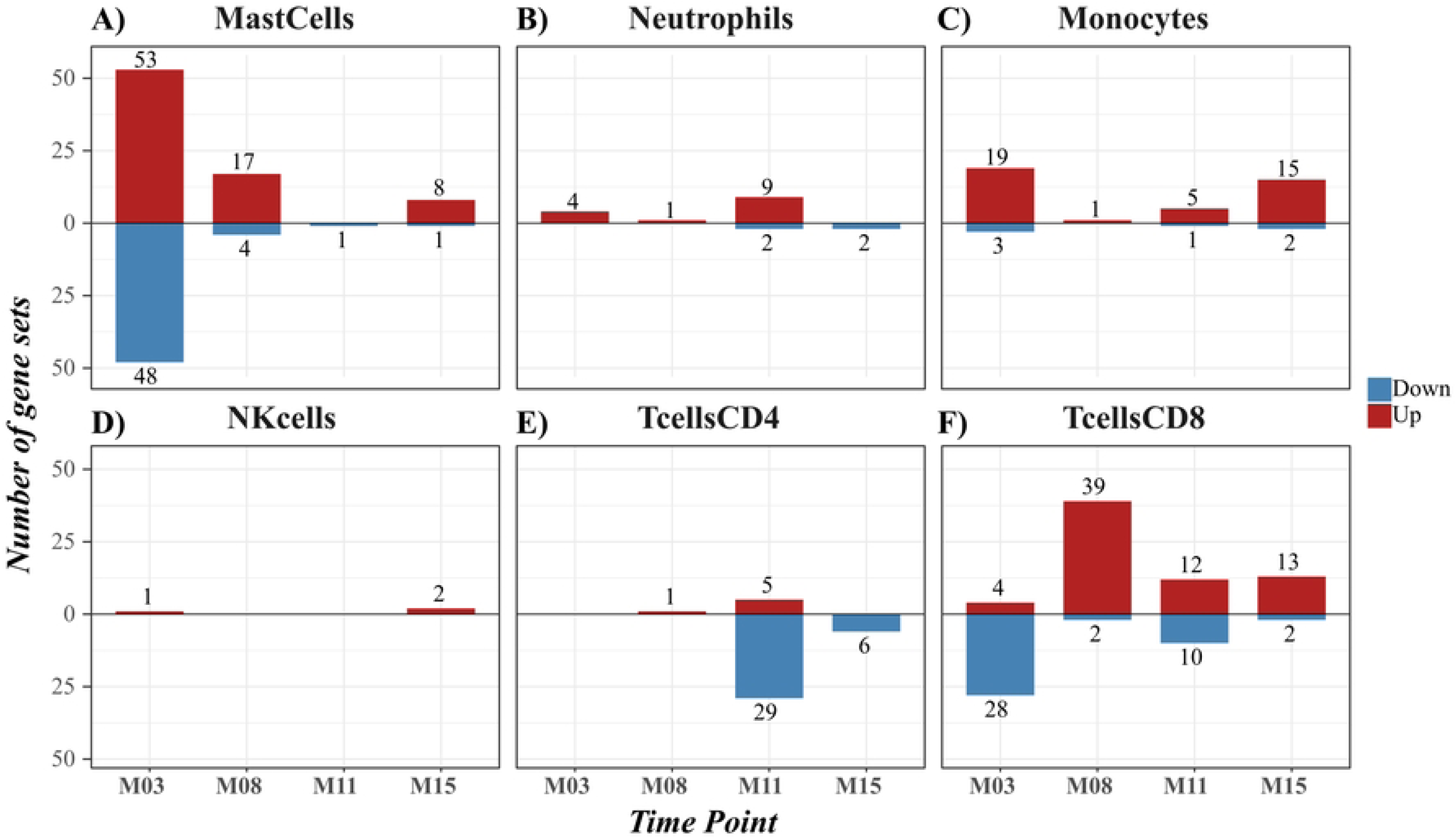
Distribution of significantly altered transcriptional programs across CIBERSORTx-inferred cell types across the AMADEE-24 mission. Bars show the number of positively enriched (red) and negatively enriched (blue) gene-set programs at each mission time point relative to baseline (BM) for inferred myeloid (A) mast cells, (B) neutrophils, and (C) monocytes, and lymphoid (D) NK cells, (E) CD4 T cells, and (F) CD8 T cells. Inferred cell-type-specific expression was imputed from bulk PBMC RNA-seq of AAs using CIBERSORTx in high-resolution mode, and gene-set scores were then computed with GSVA against the MSigDB Hallmark, GO, REACTOME, and KEGG MEDICUS collections as well as the Blood Transcription Modules (BTM) of Li et al. [29]. Changes at each mission time point relative to baseline (BM) were tested with a repeated-measures limma model. Gene-set scores with |log2FC| ≥ 0.5 and FDR-adjusted p < 0.05 were considered significant. The gene sets underlying these counts are listed in full in S7 Table.

Programs assigned to inferred myeloid cells showed the earliest and largest shifts (Fig 3A-C and Fig 4). Mast cell-assigned programs were the most extensively altered at M03, with positive enrichment of inflammatory programs (log2FC = 1.20, FDR-adjusted p = 0.002) alongside negative enrichment of homeostatic ones (log2FC = −1.27, FDR-adjusted p = 0.002). The number of altered programs fell sharply thereafter, with a small set of inflammation- and chemotaxis-associated programs still present at M15 (log2FC = 1.03, FDR-adjusted p = 0.04). Neutrophil-assigned programs were positively enriched at M03 for chemokine-receptor and myeloid effector functions (log2FC = 1.42, FDR adjusted p = 0.007), shifted toward antigen-processing and MHC class I programs at M11 (log2FC = 1.12, FDR adjusted p = 0.03), and by M15 retained only two programs, both TNF/NF-κB-related and negatively enriched (log2FC = −0.80, FDR adjusted p = 0.04). Monocyte-assigned programs showed early positive enrichment of TNF-JNK signaling at M03 (log2FC = 1.17, FDR-adjusted p = 1.4 × 10⁻⁸), which remained positively enriched at M15 (log2FC = 0.98, FDR-adjusted p = 2.0 × 10⁻⁴).

**Fig 4.**
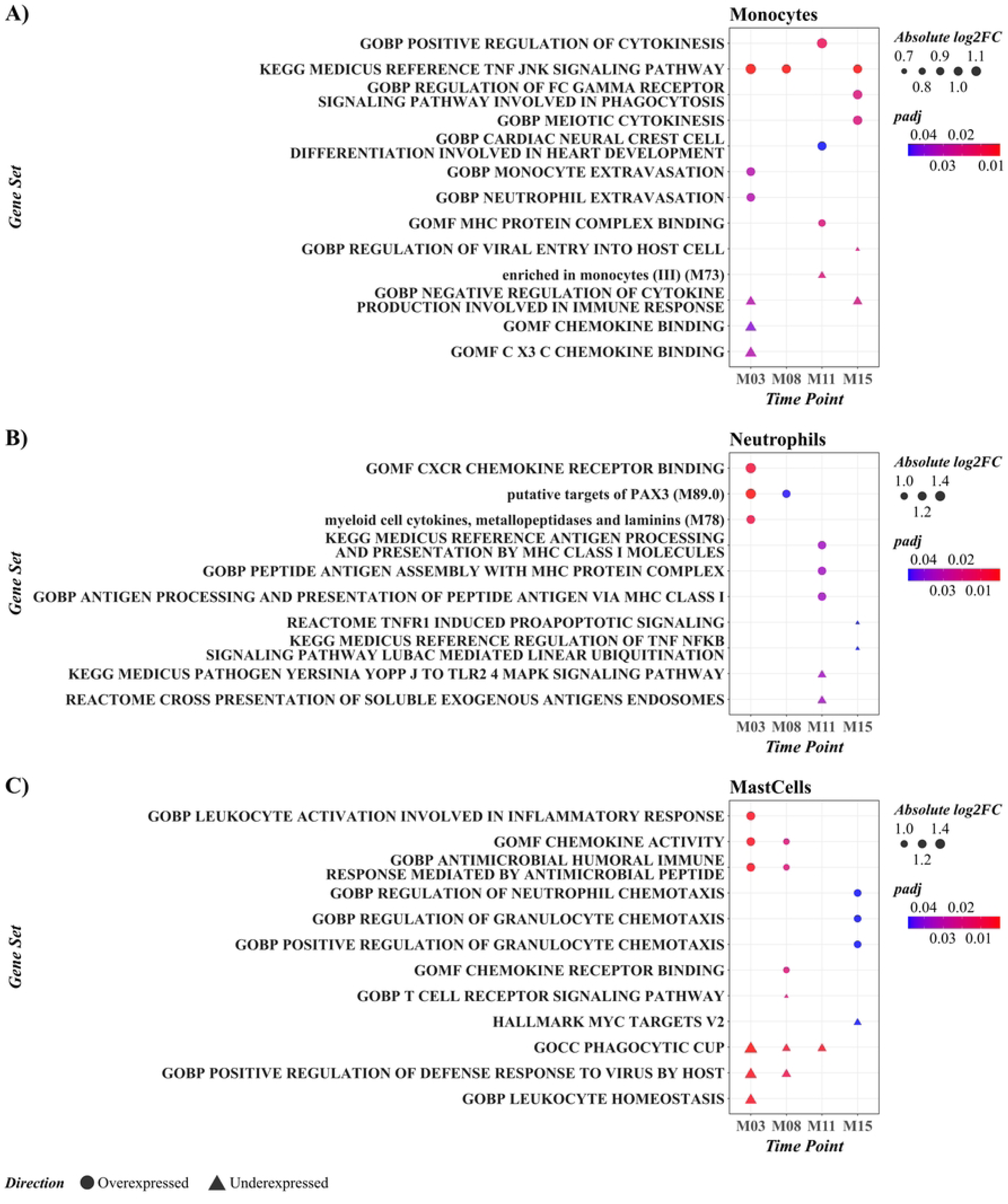
Immune-associated gene sets in deconvolution-inferred myeloid blood cell types of analog astronauts (AAs) across the AMADEE-24 mission. Gene Set Variation Analysis (GSVA) enrichment scores for inferred (A) monocytes, (B) neutrophils, and (C) mast cells. Inferred cell-type-specific gene expression was imputed using CIBERSORTx in high-resolution mode, and gene-set scores were then computed with the GSVA package against a combined collection of MSigDB Hallmark, GO, REACTOME, KEGG MEDICUS, and Blood Transcription Modules (BTM) [29]. Changes at each mission time point relative to baseline (BM) were tested with a repeated-measures limma model. Gene-set scores with |log2FC| ≥ 0.5 and FDR-adjusted p < 0.05 were considered significant. The top three up- and downregulated gene sets per time point are shown. The full table of significant gene-set scores is available in S7 Table.

Among inferred lymphoid cells, changes were dominated by the two T cell compartments (Fig 3D-F and Fig 5). CD8 T cell-assigned programs were affected at all four time points: TCR- (log2FC = −1.11, FDR adjusted p = 0.01) and adhesion-related programs (log2FC = −1.17, FDR adjusted p = 0.007) were negatively enriched at M03, T cell differentiation programs became positively enriched at M08 (log2FC = 0.99, FDR adjusted p = 0.01), and antigen cross-presentation programs at M11 (log2FC = 0.99, FDR adjusted p = 0.005). Regulation-of-myeloid-cell-activation programs were negatively enriched at M11 (log2FC = −0.91, FDR-adjusted p = 0.005) and remained so at M15 (log2FC = −1.12, FDR-adjusted p = 0.003), which also showed positive enrichment of activated T cell proliferation programs (log2FC = 0.83, FDR-adjusted p = 0.04). CD4 T cell-assigned changes were concentrated at M11 and were predominantly negative, with the dominant sets relating to regulation of type I interferon production (log2FC = −1.16, FDR-adjusted p = 0.007) and IL-7 response (log2FC = −1.13, FDR-adjusted p = 0.01). A small number of negatively enriched programs remained at M15, all in the same direction.

**Fig 5.**
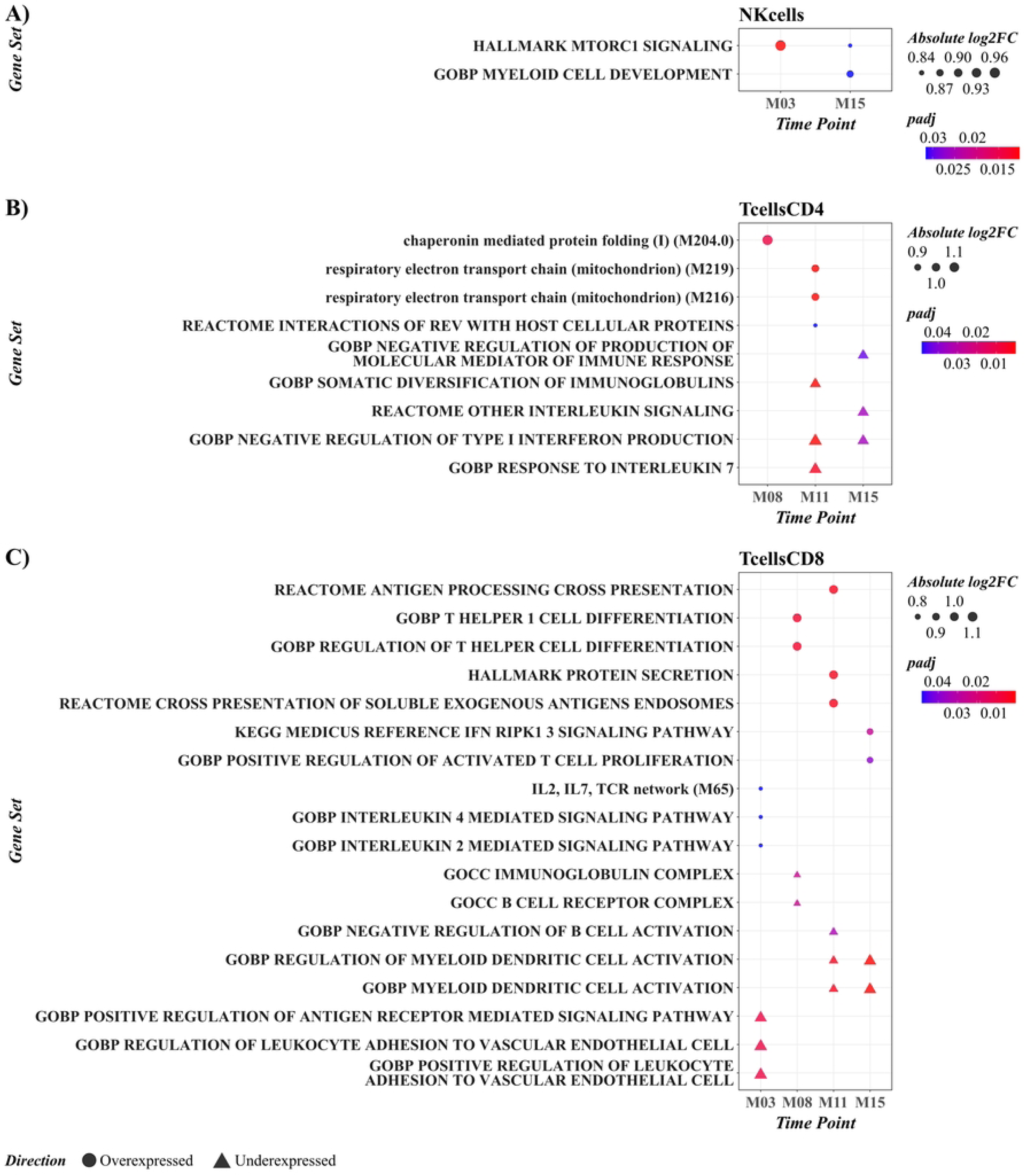
Immune-associated gene sets in deconvolution-inferred lymphoid blood cell types of analog astronauts (AAs) across the AMADEE-24 mission. Gene Set Variation Analysis (GSVA) enrichment scores for inferred (A) NK cells, (B) CD4 T cells, and (C) CD8 T cells. Inferred cell-type-specific gene expression was imputed using CIBERSORTx in high-resolution mode, and gene-set scores were then computed with the GSVA package against a combined collection of MSigDB Hallmark, GO, REACTOME, KEGG MEDICUS, and Blood Transcription Modules (BTM) [29]. Changes at each mission time point relative to baseline (BM) were tested with a repeated-measures limma model. Gene-set scores with |log2FC| ≥ 0.5 and FDR-adjusted p < 0.05 were considered significant. The top three up- and downregulated gene sets per time point are shown. The full table of significant gene-set scores is available in S7 Table.

Taken together, cell type-assigned programs associated with inflammatory responses were positively enriched early in the mission and largely, but not completely, returned to baseline by its end, whereas changes in T cell-assigned programs emerged later and were compartment-specific, with positive enrichment of proliferation- and differentiation-associated programs in CD8 T cells and negative enrichment of interferon- and IL-7-related programs in CD4 T cells.

### Individual transcriptomic trajectories in analog astronauts

Given the availability of repeated samples, we analyzed individual transcriptomic trajectories using the Self-Organizing Map (SOM) portrayal method [33,34], which projects the expression data onto a two-dimensional grid so that co-expressed genes aggregate into modules, or “spots,” that can be compared across time points and participants (see Materials and Methods).

We first characterized the landscape of transcriptional programs by combining all overexpressed gene modules from all PBMC samples. Seventeen spots (A-Q) were detected across the sample set and summarized in a global summary plot, and each was assigned a dominant biological function by over-representation analysis (Fig 6A-B). Consistent with the preceding results, most spots were strongly associated with facets of the immune response (S8 Table).

**Fig 6.**
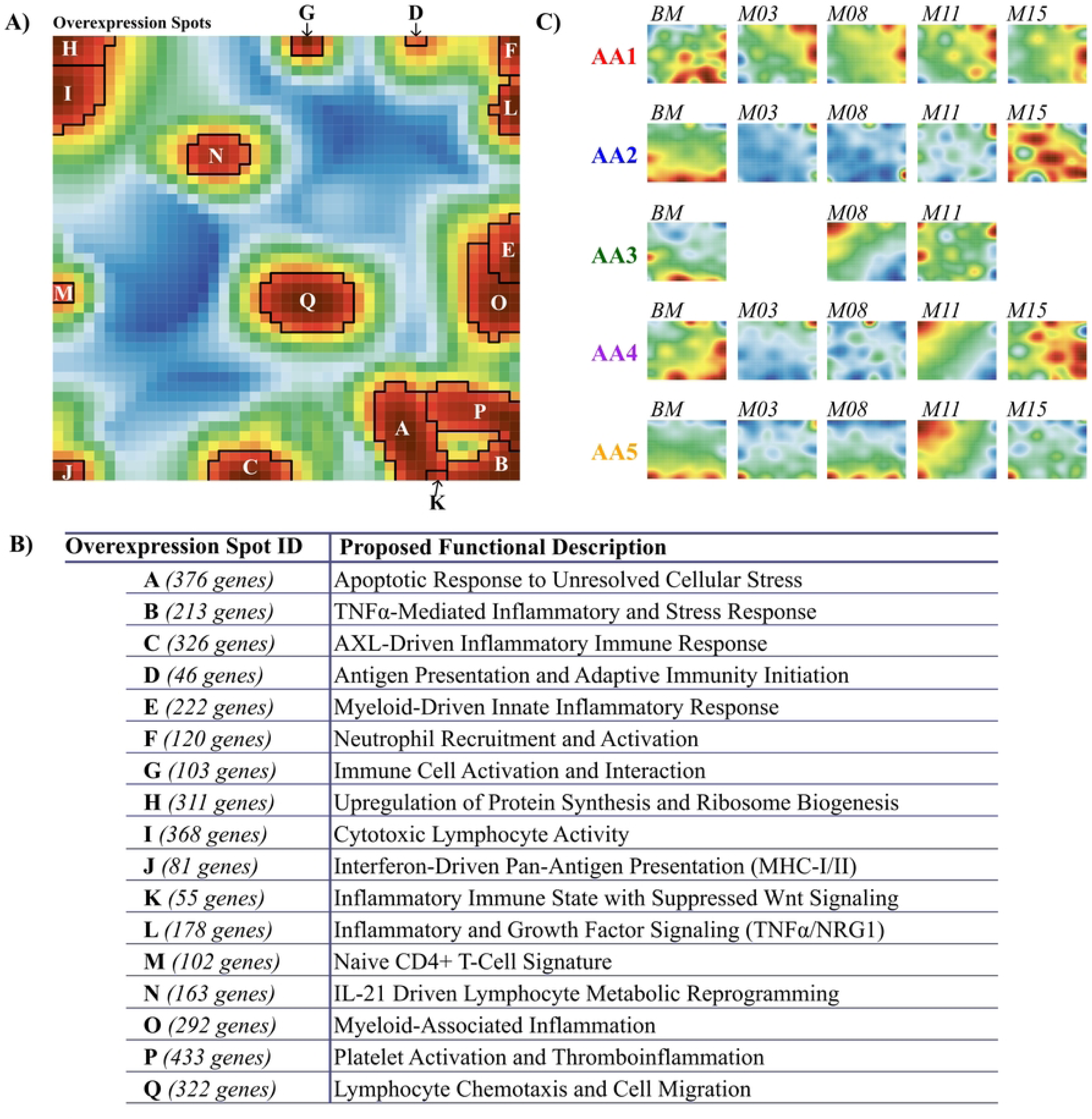
The landscape of transcriptional programs in PBMCs of analog astronauts (AAs) across the AMADEE-24 mission. (A) Global SOM summary of overexpressed gene modules (spots). PBMC transcriptomes from all AAs and time points were jointly mapped using the Self-Organizing Map (SOM) portrayal method [33], yielding modules (“spots,” labeled A-Q) of co-expressed genes with coordinated upregulation. (B) Functional annotation of SOM spots. Each spot (A-Q) was assigned a dominant biological process based on gene-set overrepresentation analysis of its constituent genes (full list available in S8 Table). (C) SOM transcriptomic portraits of AA1-AA5 across the mission. Each portrait depicts the transcriptomic state of PBMCs at a given time point, with gene expression rendered as color textures from blue to red, corresponding to under- and over-expression, respectively. Green areas represent invariant genes.

Examining the individual portraits, we observed considerable variability in spot expression, both between participants at baseline and across time points within each participant (Fig 6C). To summarize these landscapes quantitatively, we analyzed the trajectories of spot usage by multidimensional scaling (Fig 7A-E). Baseline positions differed between participants and fell into two groups by their nearest spot signatures: the baselines of AA1 and AA3 lay nearest the apoptotic stress, TNFα inflammatory/stress, and inflammatory state (Wnt↓) vectors. The baselines for AA2, AA4, and AA5 lay nearest the AXL inflammatory vector. Despite this dispersion, baseline occupied the lowest position along dimension 2 in every participant, and all mission time points lay above it. Among the four participants with complete trajectories, the largest displacement from baseline occurred at M11 in AA2, AA4, and AA5, and at M03 in AA1; in AA5, M08 nearly coincided with the baseline position. AA3 contributed only BM, M08, and M11, so neither the early-mission nor the mission-end interval could be assessed for this participant.

**Fig 7.**
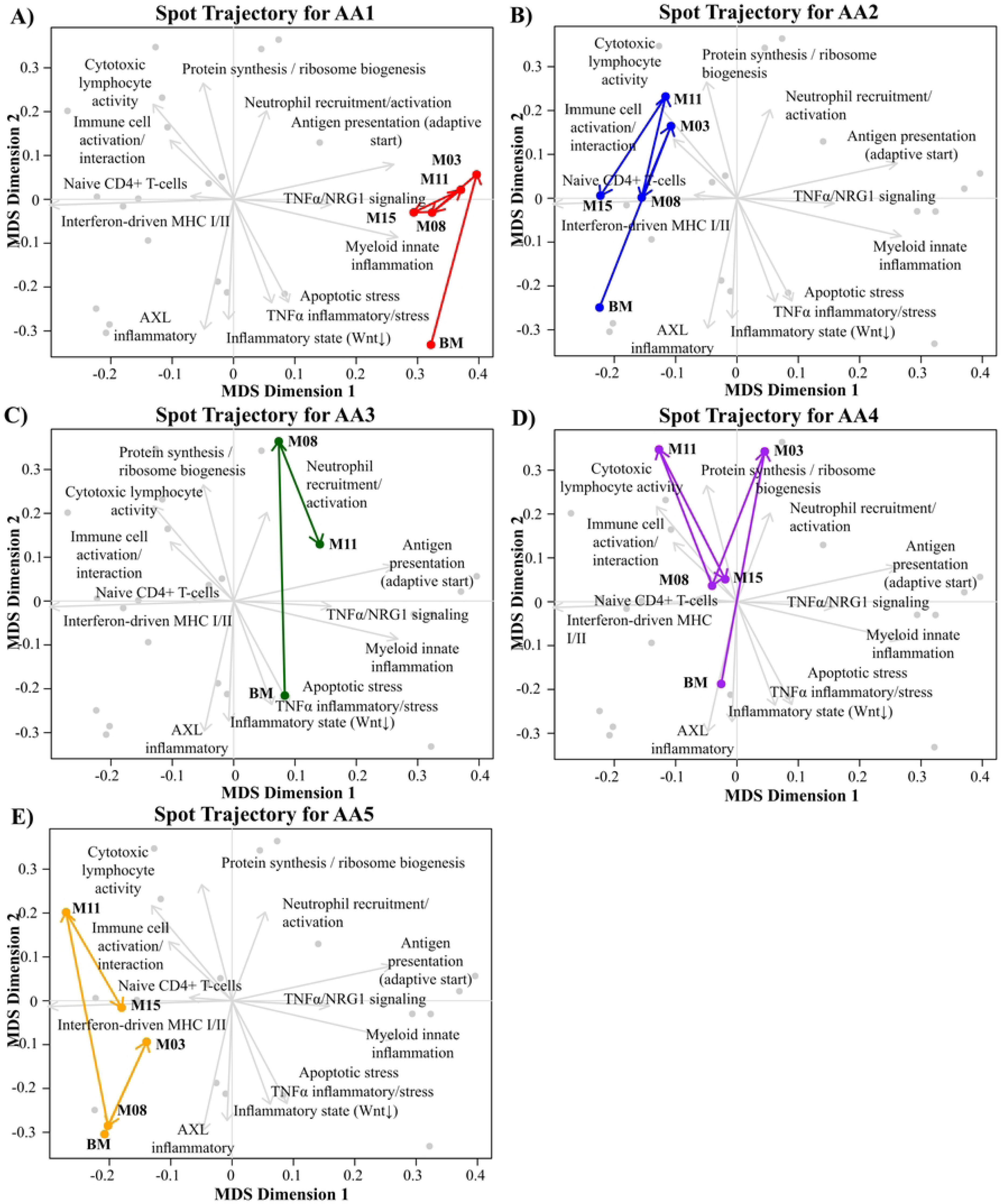
Individual transcriptional trajectories of analog astronauts (AAs) across the AMADEE-24 mission. (A-E) Multidimensional scaling (MDS) trajectories of SOM spot usage for AA1-AA5. Each panel shows the AA’s transcriptional trajectory in MDS space across time (arrows indicate temporal ordering; points are labeled by time point). Grey vectors represent the major biological spot signatures projected onto the same space, indicating their directional contribution. Movement of an AA’s trajectory toward a vector reflects increased alignment with that functional program.

A shared feature emerged at mission end. In AA1, AA2, AA4, and AA5, M15 lay closer to baseline than M11 did, without reaching baseline. In AA2, AA4, and AA5, the M15 positions lay together, near the naive CD4+ T cell and interferon-driven MHC I/II vectors, whereas the M15 position of AA1 lay nearest the TNFα/NRG1 signaling vector. The trajectories thus show substantial between-participant variability at the intermediate time points with partial convergence toward baseline at mission end.

### Trajectories of differential gene expression in analog astronauts

We identified differentially expressed genes (DEGs) at each mission time point relative to the participant’s own baseline. The highest number of upregulated genes was observed at M03 (537), followed by M11 (216), M15 (159), and M08 (55). The downregulated genes peaked at M11 (902), followed by M15 (632), M03 (481), and M08 (54) (Fig 8A; S9 and S10 Tables).

**Fig 8.**
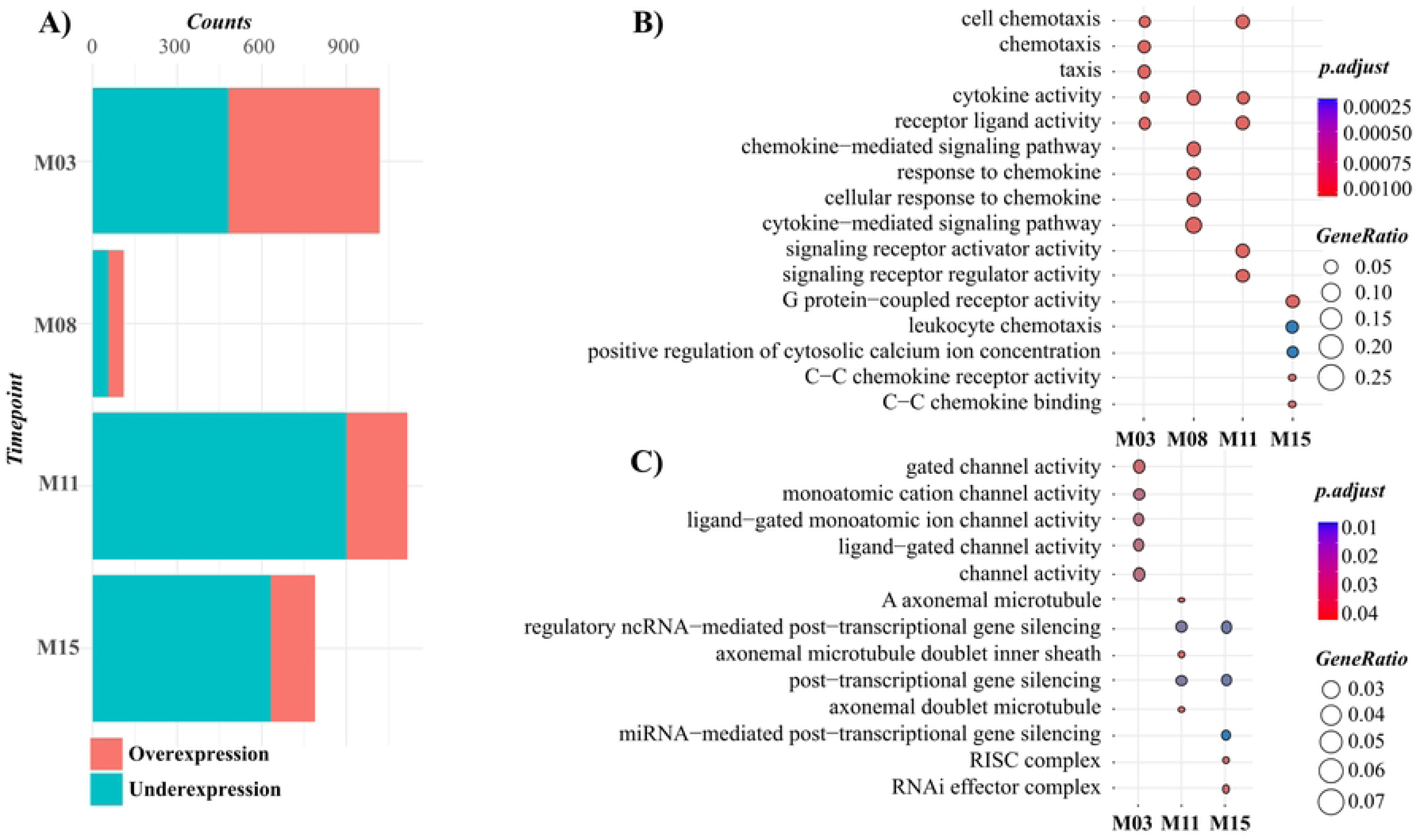
Differential expression of genes in PBMCs of analog astronauts (AAs) across the AMADEE-24 mission. Differential expression was assessed with DESeq2 using a repeated-measures (within-subject) design with analog astronaut as a blocking factor (design: ∼ AA + RIN + Timepoint), comparing each mission time point against the participant’s own baseline. Genes with |log2FC| > 1 and FDR-adjusted p < 0.05 were considered differentially expressed. (A) Number of DEGs at each mission time point, split into overexpressed and underexpressed. (B) Functional annotation of overexpressed DEGs and (C) underexpressed DEGs, from GO over-representation analysis with clusterProfiler. DEG lists are provided in S9 and S10 Tables; GO enrichment results are in S11 and S12 Tables.

These results were robust to model specification: an orthogonal limma-voom analysis with duplicateCorrelation was highly concordant with DESeq2 at every contrast (Fig E in S1 Appendix), and adding the inferred cell fractions as a single principal component of their centered log-ratio-transformed values preserved the direction of all overlapping calls (Fig F in S1 Appendix).

Across all contrasts, downregulated genes contained a significantly greater proportion of non-coding transcripts than upregulated genes (unique coding: 397 up versus 470 down; unique non-coding, excluding uncharacterized transcripts: 104 up versus 355 down; Fisher’s exact test p < 2.2 × 10⁻¹⁶). Biotype annotation was retrievable for 104 of 239 (44%) upregulated and 355 of 944 (38%) downregulated non-coding transcripts. Among annotated transcripts, lncRNAs predominated in both directions (77, 74% of upregulated; 216, 61% of downregulated), with the downregulated set containing higher counts of other classes, principally snoRNAs and miRNAs (S10 Table). The unannotated fraction consists predominantly of clone-based GENCODE identifiers with no functional characterization.

Enrichment analysis of upregulated DEGs was dominated at all time points by terms associated with inflammation, cell chemotaxis, proliferation, and angiogenesis (Fig 8B; S11 Table). Twenty-one terms were enriched at all four contrasts, predominantly chemotaxis and leukocyte migration, cytokine- and chemokine-mediated signaling, and angiogenesis. Terms associated with downregulated DEGs were far fewer and were concentrated at M11 and M15, where they related principally to gene silencing and RNA interference; these terms comprise protein-coding components of the silencing machinery rather than the non-coding transcripts themselves (Fig 8C; S12 Table). Enrichment analysis of the upregulated lncRNA set [47] returned neutrophil activation involved in immune response as the leading term, alongside adaptive immune system and antigen processing-cross presentation, whereas downregulated lncRNAs were enriched for metabolic processes including phosphatidylinositol biosynthesis (S13 and S14 Tables). It should be noted, that these assignments are derived from co-expression rather than from direct functional annotation, and describe the biological programs of protein-coding genes co-expressed with the input lncRNAs.

We next classified DEGs by their sequence of expression states (upregulated, unchanged, or downregulated) across the four mission contrasts, yielding 31 distinct temporal patterns (Fig 9; S15 Table). Of 2,042 DEGs, 1,339 (66%) met criteria at a single time point, 446 at two, 223 at three, and 34 at all four. Twenty genes were upregulated at all four contrasts, including the granulocyte-associated *FCGR3B, CXCR1, CXCR2,* and *CXCL1*; fourteen were downregulated at all four and comprised largely low-abundance, non-coding or unannotated transcripts with no established PBMC function. Eight genes were differentially expressed in opposite directions at different time points.

**Fig 9.**
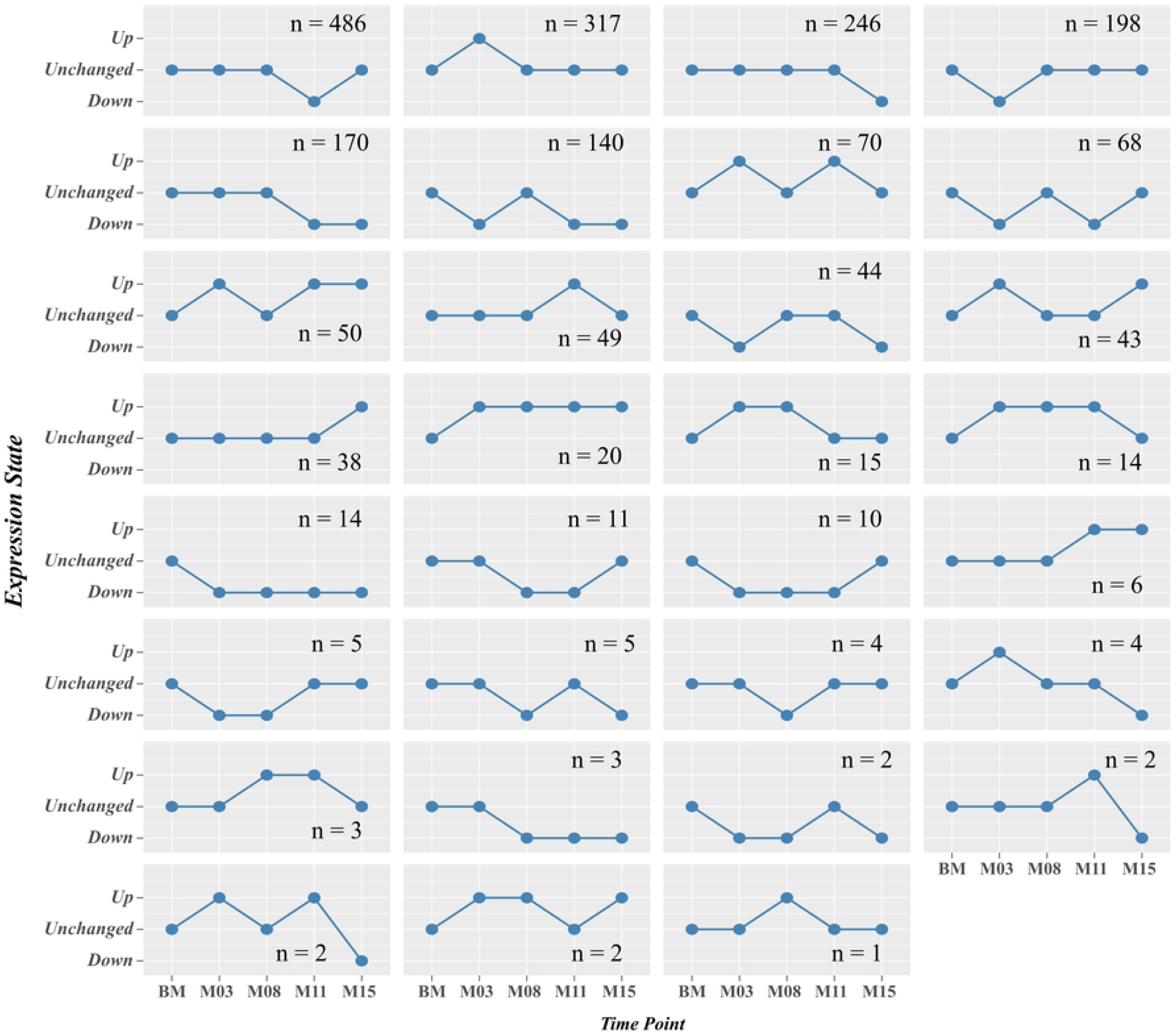
Temporal trajectories of differentially expressed genes (DEGs) across the AMADEE-24 mission. DEGs were partitioned into 31 discrete trajectory groups based on their state sequence across time (overexpressed, unchanged, or underexpressed) BM→M03→M08→M11→M15. Each mini-panel shows the group’s trajectory (y-axis: expression state) and the number of genes (n) in the group. DEGs were called at |log2FC| > 1 and FDR-adjusted p < 0.05. Full group membership is provided in S15 Table.

To confirm that the temporal pattern was not driven by the unbalanced sampling, we repeated the analysis restricted to the four participants with complete trajectories (AA1, AA2, AA4, AA5): the rank order of time points by DEG number was identical, the direction of the dominant response at each contrast was preserved, and 90 to 99 percent of DEGs were recovered at every contrast except the mid-mission minimum M08 (Fig G in S1 Appendix).

Collectively, these results suggest a coordinated inflammatory, partially granulocyte-associated transcriptional signature relative to baseline at every mission time point, with the largest upregulated response at M03, the largest downregulated response at M11, and a marked reduction of differential expression at M08.

### Multiplex analysis of protein levels in plasma of analog astronauts

We quantified plasma levels of 13 circulating cytokines and tissue-remodeling markers associated with inflammation at five mission time points (S16 Table). Relative to baseline, only CD163 was significantly reduced after correction, at M15 (log2 estimated difference = −0.98, nominal p = 0.001, FDR-adjusted p = 0.01).

## Discussion

In this study, we evaluated longitudinal molecular changes in PBMCs and plasma of analog astronauts (AAs) of AMADEE-24 Mars analog mission. Molecular responses varied considerably between AAs, as were also reported in spaceflight for exosomal miRNA [6], whole-blood gene expression in Shuttle crews [49], and hair-follicle gene expression in ISS crew [50]. Despite this heterogeneity, group-level comparisons with baseline identified inflammation- and aging-associated signals in PBMCs and plasma, suggesting that the combined ground-phase stressors of a simulated Mars mission may perturb these processes even without microgravity and ionizing radiation.

Aging-, senescence-, and telomere-maintenance-associated gene sets changed transiently during the mission, accompanied by a nominal decrease in genomic telomere length and a nominal increase in transcriptomic age, neither sustained at M15. Comparable reversible aging-related changes in blood cells have previously been linked to acute inflammation in infectious illness, suggesting that molecular aging signals can track acute inflammation, although these settings differ from responses in healthy analog astronauts. Thus, transcriptomic age rose and then resolved with the inflammatory course in COVID-19 survivors [51], and telomeres shortened reversibly after successful treatment of *P. falciparum* malaria episode [52]. In contrast, DNA-methylation aging biomarkers decreased during the chronic phase of the Mars-500 analog mission [53], and in spaceflight telomeres tended to lengthen in flight and shorten after return [54–56]. Molecular aging signals may therefore depend on the specific exposures and mission phase rather than being a uniform feature of mission-associated stress.

The transient aging-associated signals paralleled inflammation-related transcriptional changes across the mission. We observed early shifts in inferred neutrophil and mast cell fractions, and upregulation of inflammation-related transcriptional programs in the inferred myeloid compartment.

The appearance of neutrophil- and mast-cell-associated signatures is notable, since Ficoll gradient isolation is expected to deplete granulocytes and mast cells are largely tissue-resident. Several explanations are plausible. Residual granulocyte contamination of the mononuclear layer can occur during density-gradient separation. However, the inferred fractions of neutrophils in baseline were negligible, suggesting correct operation of the isolation protocol, though performance of the method can be different when isolating cells at different time points. Another possibility is that activated or immature low-density neutrophils exhibit reduced density and co-sediment with PBMCs on Ficoll gradients under inflammatory conditions, and their presence in the mononuclear fraction is itself regarded as a marker of systemic inflammation [57,58]. Consistent with the latter, myeloid-lineage transcripts, including the lncRNAs *PIRAT1* and *LUCAT1* [59], the miR-223 host gene *MIR223HG* [60], and the *NCF1* pseudogenes *NCF1B* and *NCF1C* [61], were differentially expressed at the same time points at which the inferred neutrophil fraction increased (Fig H in S1 Appendix). The mast-cell signal, in contrast, is not readily explained by either mechanism. Because cell identity is inferred rather than measured, deconvolution may have attributed expression from a co-isolating population to mast cells, so inferred fractions should not be read as true abundances. In line with this, canonical mast-cell transcripts (*TPSAB1*, *TPSB2*, *TPSD1*, *CPA3*, *CMA1*, *KIT*) were not differentially expressed at any time point (S9 and S10 Tables).

Our findings are consistent with an early acute inflammatory response. In the 14-day NEEMO mission, granulocyte CD11b (β2-integrin) expression increased at mission days 7 and 13, although under hyperbaric hyperoxia [62]. In the Mars-105 isolation study, urine proteomics showed an early inflammatory signature that resolved during confinement [63]. Although attributed to dietary salt, it did not re-emerge when salt intake was raised mid-mission, consistent with an association with the combined stressors of the early mission phase.

Differentially expressed genes (DEGs) were detected at every mission time point, with upregulated genes peaking at M03 and downregulated genes at M11 and M15, the latter disproportionately non-coding. A directional imbalance in the coding/non-coding composition of DEGs has been described in acute inflammatory states, but its direction is not conserved: non-coding transcripts were over-represented among downregulated genes in septic leukocytes [64] and among upregulated genes after endotoxin challenge in PBMCs [65], suggesting a context-dependent phenomenon rather than a fixed signature. To our knowledge, this asymmetry has not been examined in healthy individuals under operational stress. In our data, upregulated non-coding genes were co-expressed with immune-response genes and downregulated ones with metabolic genes. Moreover, downregulated coding genes at later time points were enriched for gene-silencing and RNA-interference terms.

Individual genes followed diverse temporal trajectories that grouped into transient, sustained, and biphasic classes. Most DEGs (66%) reached significance at a single time point, consistent with transient responses to discrete events during the mission [66,67]. A smaller set was persistently upregulated across all four contrasts and was dominated by granulocyte-associated genes (e.g., *FCGR3B, CXCR1, CXCR2, CXCL1*), indicating a sustained, partially granulocyte-associated inflammatory signature [68]. A third group was biphasic, showing two separated episodes of significant deregulation with an intervening return toward baseline [69]. One smaller group of such genes, including the immediate-early and inflammatory genes *FOSL1, NR4A1, IL1A,* and *TNFSF9*, reversed direction between time points. The other genes were repeatedly deregulated and separated by one or two time points where expression was unchanged compared to baseline. Inflammatory terms were enriched among biphasic genes irrespective of their final state at M15. This is consistent with a non-monotonic inflammatory course that, together with the sustained overexpressed gene set, may suggest partial rather than complete resolution by mission end.

The plasma proteomic data was consistent with attenuation of this early inflammatory response toward mission end. Among the 13 circulating markers, the monocyte/macrophage-associated scavenger receptor CD163 was significantly reduced at M15. Taken together, the transcriptomic trajectories, partially consistent with the proteomic data, suggest an early inflammatory response attenuated by the end of the mission but not returned to baseline.

Beyond the specific molecular signals, this study also demonstrates the feasibility of longitudinal, multi-modal molecular monitoring in an analog-astronaut mission setting. From limited blood volumes collected at five time points from a small crew under field conditions, we measured telomere length, performed PBMC RNA sequencing, and quantified plasma proteins. Coordination with the mission’s ground support team allowed samples to be transferred immediately after collection to a laboratory 60 km from the mission site and processed within 3 hours. Alternatively, blood can be collected into stabilizing reagents and processed after the mission, but this restricts the range of possible assays, many of which, including standard flow-cytometric immunophenotyping, require fresh cells. Because our study was initially designed around such post-mission processing, flow cytometry was not included, and cell-type composition could only be inferred computationally. The small cohorts typical of space and analog missions [16,17,53,54,56,63] require analytical approaches different from those used in larger studies [70,71]. Because our data were longitudinal, we used a repeated-measures framework in which analog astronaut identity was modeled as a random or blocking factor, accounting for the correlation among samples collected from the same individual.

Our study has several limitations worth discussing. First, our study had no control group, no replicate baseline or post-mission sampling, and no manipulation of individual stressors, so the observed associations reflect the combined analog-mission environment rather than any single stressor. Being the analog mission, AMADEE-24 also lacks the defining exposures of spaceflight, such as microgravity and ionizing radiation [72], and its 15-day window captures only an acute response, permitting no inference about longer-term trajectories or persistence after the mission. Sleep, fatigue during confinement were not recorded and could not be related to the molecular data.

Second, the cohort was small and incompletely sampled, with complete time courses for only four of six analog astronauts (see Materials and Methods and S1 and S2 Tables). We addressed pseudoreplication with the repeated-measures framework for analysis of molecular data. Also we performed an orthogonal limma-voom analysis and a sensitivity analysis with an inferred cell-composition covariate that yielded concordant results.

Third, cell-type fractions and cell-type-specific programs were inferred from bulk RNA-seq rather than measured, and should be read as transcriptional programs consistent with particular cell types, not as cell abundances or states [26,27]. No functional or clinical correlates (e.g., C-reactive protein or functional immune assays) were measured, so the inflammatory and aging interpretations remain molecular.

The lessons on feasibility from this study, together with the gaps identified above, have informed the design of a comparable study planned for the AMADEE-27 analog mission (https://oewf.org/en/amadee-27/).

Collectively, our data suggest an early acute inflammatory response at the transcriptome level in analog astronauts during the mission, which tended to attenuate but had not fully returned to baseline by mission end. This pattern is consistent with evidence that sterile (non-infectious) inflammation can be triggered by a range of physiological and psychological stressors, including altered routines and circadian disruption, dietary change, sleep restriction, and psychosocial stress, several of which occur concurrently during ground-based analog missions [73]. Given the limitations of the study, these results should be interpreted as associative and hypothesis-generating. They raise questions for further studies: the relative contribution of individual mission stressors compared with their combined effect; how this response evolves over longer mission durations and under in-flight exposures absent from analog settings, such as microgravity and radiation; and whether it ultimately resolves or progresses toward chronic inflammation. Addressing these questions will help identify health risks for astronauts and will be essential for developing precision strategies that preserve immune resilience during exploration-class missions. Given the operational constraints and limited medical facilities inherent to spaceflight, low-burden countermeasures that promote the resolution of inflammation, such as omega-3 (n-3) fatty acid supplementation and specialized pro-resolving mediators [74,75], represent a promising direction for future research.

## Data Availability

RNA-seq data have been deposited at GEO under accession GSE341693. The raw RNA-seq data have been deposited at dbGaP under accession phs004527. All original code and analysis-ready data have been deposited at Zenodo at https://zenodo.org/records/21859878. Any additional information required to reanalyze the data reported in this paper is available upon reasonable request.

## Acknowledgments

We thank the Armenian Space Forum Foundation and its founding CEO, Mr. Hayk Aslanyan, as well as the Austrian Space Forum for organizing and supervising the AMADEE-24 mission and for providing broad opportunities to propose and conduct scientific experiments. We are also grateful to the AMADEE-24 analog astronauts for their dedication and participation in this study.

During the preparation of this work, the authors used Claude Opus 4.8 and Claude Opus 5.5 (Anthropic; the latter through Claude Code) to improve the readability and language of the manuscript, assist with copyediting, reformat the manuscript to journal requirements, suggest wording for revised passages, identify candidate references, and cross-check statements against the supplementary data tables. The authors verified all suggested references against the original publications, checked all data-related statements against their own analysis outputs, and reviewed and edited all content; they take full responsibility for the content of the publication.

## Author Contributions

**Conceptualization:** Gernot Groemer, Arsen Arakelyan.

**Data curation:** Siras Hakobyan, Ani Stepanyan.

**Formal analysis:** Suren Davitavyan, Meline Hakobyan, Yeva Bareghamyan, Maria Nikoghosyan, Artur Muradyan, Arsen Arakelyan.

**Funding acquisition:** Arsen Arakelyan.

**Investigation:** Gisane Lazaryan, Narineh Kianian, Andranik Chavushyan, Tamara Sirunyan, Lilit Ghukasyan, Arpi Minasyan, Hovsep Ghazaryan, Gohar Mkrtchyan, Sofi Atshemyan, Gevorg Martirosyan, Varduhi Hayrapetyan, Lana Karapetyan.

**Supervision:** Arsen Arakelyan.

**Visualization:** Suren Davitavyan, Arsen Arakelyan.

**Writing – original draft:** Karine Mayilyan, Ani Stepanyan, Gernot Groemer, Roksana Zakharyan, Arsen Arakelyan.

**Writing – review & editing:** Gisane Lazaryan, Narineh Kianian, Suren Davitavyan, Siras Hakobyan, Andranik Chavushyan, Tamara Sirunyan, Lilit Ghukasyan, Arpi Minasyan, Meline Hakobyan, Hovsep Ghazaryan, Yeva Bareghamyan, Maria Nikoghosyan, Gohar Mkrtchyan, Sofi Atshemyan, Karine Mayilyan, Gevorg Martirosyan, Varduhi Hayrapetyan, Lana Karapetyan, Artur Muradyan, Ani Stepanyan, Gernot Groemer, Roksana Zakharyan, Arsen Arakelyan.

## Supporting Information

### S1 Appendix. Supplementary figures

Fig A. Analog Astronauts’ sex assignment using the Immune Sex Expression Signature (iSEXS) [32].

Fig B. Individual trajectories of telomere length and transcriptomic clocks in analog astronauts during the AMADEE-24 mission.

Fig C. Aging-related signals in analog astronauts (AAs) during AMADEE-24.

Fig D. Longitudinal trajectories of the three CIBERSORTx-inferred cell types with significant baseline-referenced changes at M03.

Fig E. Orthogonal validation of the DESeq2 differential expression results with limma-voom. Fig F. Sensitivity of bulk RNA-seq differential expression to the composition covariate.

Fig G. Comparison of DEG counts at each mission time point for all samples (AA1, AA2, AA3, AA4, AA5, and AA6) versus the complete-case set (AA1, AA2, AA4, AA5).

Fig H. Longitudinal trajectories of myeloid-associated non-coding transcripts across the AMADEE-24 mission.

**S1 Table. Participant characteristics and sampling schedule across the AMADEE-24 mission.**

**S2 Table. Per-participant sample and data availability by assay type and mission time point.**

**S3 Table. Bulk RNA sequencing metrics.**

**S4 Table. Statistics for GSZ scores across aging, telomere, and senescence gene sets.**

**S5 Table. Statistics for telomere length and RNA-based aging clocks (RNAAgeCalc and BAGE).**

**S6 Table. CIBERSORTx cell fraction comparisons versus baseline.**

**S7 Table. Differentially enriched transcriptional programs across six inferred cell types (mast cells, neutrophils, monocytes, CD4 T cells, CD8 T cells, NK cells).**

**S8 Table. Functional enrichment of self-organizing map (SOM) spots against gene set collections.**

**S9 Table. Upregulated genes at each mission time point relative to baseline. S10 Table. Downregulated genes at each mission time point relative to baseline.**

**S11 Table. GO term enrichment for upregulated genes at each mission time point relative to baseline.**

**S12 Table. GO term enrichment for downregulated genes at each mission time point relative to baseline.**

**S13 Table. Functional terms enriched among protein-coding genes co-expressed with upregulated lncRNAs (lncRNAlyzr, ARCHS4 co-expression libraries).**

**S14 Table. Functional terms enriched among protein-coding genes co-expressed with downregulated lncRNAs (lncRNAlyzr, ARCHS4 co-expression libraries).**

**S15 Table. Trajectory groups of differentially expressed genes, classified by their expression-state sequence (upregulated, unchanged, or downregulated) across the four mission contrasts.**

**S16 Table. Statistics for plasma levels of circulating cytokines and tissue-remodeling markers (13-plex panel) across mission time points.**

